# An advanced genetic-based microbial isolation strategy enables the construction of a synthetic anaerobic microbial consortium

**DOI:** 10.64898/2026.12.17.775011

**Authors:** Ginevra Giangeri, Marie Karen Tracy Hong Lin, Stefano Campanaro, Irini Angelidaki

## Abstract

Understanding the intricate dynamics of anaerobic microbial communities is crucial for advancing applications in bioeconomy-related environmental biotechnology. This study presents a novel high-throughput method for isolating and cultivating anaerobic microorganisms, either as single cells or as co-cultures of two syntrophic species. The method was demonstrated on enriched archaeal methanogenic microbial communities. The strategy combines fluorescence in-situ hybridization of molecular beacons with a single-cell dispensing technology. By targeting methanogenic marker genes, the method enabled isolation of viable methanogens, such as *Methanosarcina barkeri* DTU3, and other mutualistic partners. Tailored media are critical for fostering cooperation among community members. For this reason, minimal media supporting methane production and syntrophic interactions were selected for the cultivation of isolated cells. To demonstrate the effectiveness of the method, a co-culture exposed to different conditions was analyzed through metagenomic sequencing. This analysis revealed the presence of three species characterized by complementary metabolic functions, with acetate metabolism and amino acid dependencies playing a central role in community stability. This method provides a robust platform to select and isolate microorganisms for the design of tailored microbial communities, and has applications in bioenergy production, bioremediation, and discovery of novel microorganisms for the production of value-added molecules.

## 1. Introduction

Microbial life extends to nearly every ecological setting on Earth and gaining insights into microbiome dynamics and interactions is vital for unraveling ecosystems functionality^1^. Particularly, in low redox environments, including sediments, wetlands, hydrothermal vents, and animal intestinal tracts, microorganisms evolved various strategies to thrive, including different types of syntrophic relationships^2^. In such forms of mutualistic behavior, one species consumes the metabolic byproducts of another, helping to maintain a favorable redox balance and reduce energy maintenance costs^3^. While microbial isolation is fundamental to identify the role of the individual species in their characteristic habitats, the tight association between the symbiotic partners, whether metabolic or physical, makes the isolation attempts extremely challenging^4^. Moreover, the specific growth requirements, or environmental conditions created by microbial interconnections, are difficult to replicate in laboratory settings, highlighting the need for developing specialized techniques or novel approaches to overcome these barriers.

Among the low redox biosystems, anaerobic digestion (AD) stands out as one of the most widely studied cases for bioenergy production^5^. Indeed, AD constitutes an established biotechnology for organic residues management. The complex process involves an intricate microbial community breaking down organic wastes to the final product of methane through several consecutive steps^6^. The AD performance and stability are closely correlated to the microbiome involved in the mechanism. Numerous anaerobic species operate close to the thermodynamic equilibrium limiting ATP production^7^. Therefore, microorganisms have established efficient cooperative networks to withstand such a challenging environment. The thermodynamic constraints characterizing AD, limit the capabilities to cultivate obligate syntrophs as pure cultures, thus only a minor fraction of the microbiome has been isolated^4^. Specifically, methanogens, which play a crucial role in this microbiota, establish obligately mutualistic metabolisms with syntrophic partners (e.g. syntrophic acetate-oxidizing bacteria), thereby hindering lab cultivation and limiting our understanding of their physiological diversity^4,8^. Conventional cultivation strategies struggle to mimic their natural environment, underrepresenting methanogenic species in pure cultures. Traditional techniques, including roll-tubes, serial dilutions, and anaerobic bottle cultivations, successfully isolated anaerobic microorganisms and syntrophic partners, although being labor-intensive procedures, prone to contamination^9–12^. Moreover, many anaerobic microorganisms cannot be cultivated, as described by the “great plate count anomaly”^13^, which refers to the discrepancy between the number of viable microbial cells observed under a microscope and the much lower number of colonies that grow on culture plates in a laboratory. This discrepancy highlights that only about 1% of microbial species can be cultivated using traditional methods. In the last decade, experimental designs assisted by computational approaches have been employed to isolate or characterize the AD microbiota^14–16^. For instance, molecular techniques like fluorescence *in situ* hybridization (FISH) enabled the study of methanogens spatial distribution without cultivation^17–19^. Innovations such as live-FISH facilitated real-time visualization of intact microbial cells in their natural environment^18^. Despite being effective for microbial species visualization and spatial distribution, FISH-based technologies are underutilized for isolation or cultivation, mainly because traditional FISH does not retain cells viability. A novel high-throughput molecular technique, FISH Transcript Annealing Molecular Beacons (FISH-TAMB), enabled to perform rapid labeling under mesophilic conditions, while retaining cells viability^20^.

Cultivation barriers have driven the field toward cultivation-independent approaches, which have dramatically expanded our understanding of microbial diversity and interactions. In this context, Next-generation sequencing (NGS) has paved the way for microbiome characterization, particularly through metagenomics, making a pivotal breakthrough for analyzing microbiomes in both natural environments and engineered systems^14,21^. Such technologies provided taxonomic and functional insights into microbial communities, bypassing the need for cultivation. While metagenomics was revolutionary, a large portion of the AD microbiota remains poorly characterized^22^. NGS set the stage for the development of genome-scale metabolic modeling (GSMM) and flux balance analysis (FBA), initially applied to single species, and then extended to the microbial community level^23–25^. These advances have furthered the understating of microbial metabolism and interactions, though, still require experimental validation emphasizing once more the need to isolate and cultivate the individual species.

The AD microbiome harbors untapped potential for novel enzymes and pathways, essential for advancing biotechnology. To realize this potential, there is a critical need to isolate and cultivate core species involved in AD processes. Combining metagenomics with cutting-edge molecular biology and microbiology techniques offers a promising path toward solving the AD microbiota enigma and optimizing its functional capabilities.

To achieve the results of this study, we developed a rapid, high-throughput strategy for isolating anaerobic syntrophic microorganisms, addressing a major bottleneck in microbiome research. While FISH-TAMB has previously been used to label active microorganisms within complex communities, it has not been applied as a tool to guide the isolation and cultivation of anaerobic microbes. By adapting this technique for cell-specific targeting and combining it with single-cell dispensing, we enabled the establishment of co-cultures under controlled conditions, a critical step for capturing metabolically interdependent species such as methanogens, which are rarely culturable in isolation. This workflow further integrates random cell pairing to uncover novel syntrophic partners, and sorting and co-cultivation in microliter-scale volumes, enabling the recovery and functional screening of complex microbial partnerships. While each component builds on established tools, their integration into a pipeline specifically optimized for recovering syntrophic consortia, particularly those involving methanogens, represents a considerable biotechnological advancement. Using this approach, a tri-culture system was isolated and explored as a case study to validate the isolation strategy, demonstrating how medium composition influences microbial interactions.

## 2. Materials and methods

### 2.1 Microbial culture for isolation process

The initial culture selected for the isolation and characterization process was previously described^26^. Briefly, the microbial culture was adapted for twelve generations to grow in Basal Anaerobic (BA) medium^27^ with acetate (2 g/L, sodium acetate anhydrous, ReagentPlus®, ≥99.0%, CAS No. 127-09-3, Merck, Denmark) to enrich for methanogens, and yeast extract (0.2 g/L, yeast extract for use in microbial growth medium, CAS No. 8013-01-2, Merck, Denmark) to support microbial growth. The medium was supplemented with polyaniline-coated plastic materials as conductive material. The isolation was performed at the 9^th^ generation.

### 2.2 FISH-TAMB probes design and validation

Metagenomics data used for probes design were previously deposited to SRA with Bioproject PRJNA1063026. Two FISH-TAMB were designed as previously described by Harris and colleagues^20^ (Table 2). The fluorophore used was 6-Carboxyfluorescein (6-FAM DOPE, Biomers.net GmbH, Germany) while the quencher was Dabcyl (Dabcyl Mol. Beacon, Biomers,net GmbH, Germany). One molecular beacon (MB) – part of probe MAMS – was designed to target the most abundant acetoclastic methanogen within the sample (assigned MAG name: *Methanosarcina* sp. DTU142^26^). Specifically, the probe was designed to hybridize with a portion of the mRNA transcribed from the methanogenic marker gene *mcrA*, encoding the alpha subunit of methyl-coenzyme M reductase which catalyses the last step of methanogenesis and the first step of anaerobic methane oxidation. The MB was tailored to anneal also with hydrogenotrophic and methylotrophic methanogens present in the culture, as can be observed from the multi-alignment (Table 1). The second MB (part of probe H) was designed to target hydrogenotrophic methanogens having high relative abundance in the culture despite the medium was supplemented with acetate^26^ (Table 1). In the design of MBs, multi-alignment of *mcrA* was performed with MAFFT^28^ (v 7.525) to identify highly conserved regions present in the coding sequence (CDS) of the targeted archaea. Based on these regions (Table 1), degenerate bases were incorporated into the probe design to minimize mismatches across diverse *mcrA* variants (Table 2). Subsequently, BLAST was run to ensure specificity, using Bacteria (taxid: 2) and Archaea (taxid: 2157) as target databases^29^. Additionally, the results were cross-referenced with previously generated metagenomics data to ensure that unintended species identified in BLAST were absent from the community dataset^26^. Thermodynamic evaluations to estimate the free energy change of probe/target duplex formation and of the formation of probe structure in silico were achieved with MathFISH^30^. Additionally, the probe designed by Harris and colleagues was used as positive control (Table 2). All MBs were ordered from Biomers.net GmbH (Germany).

**Table 1.**
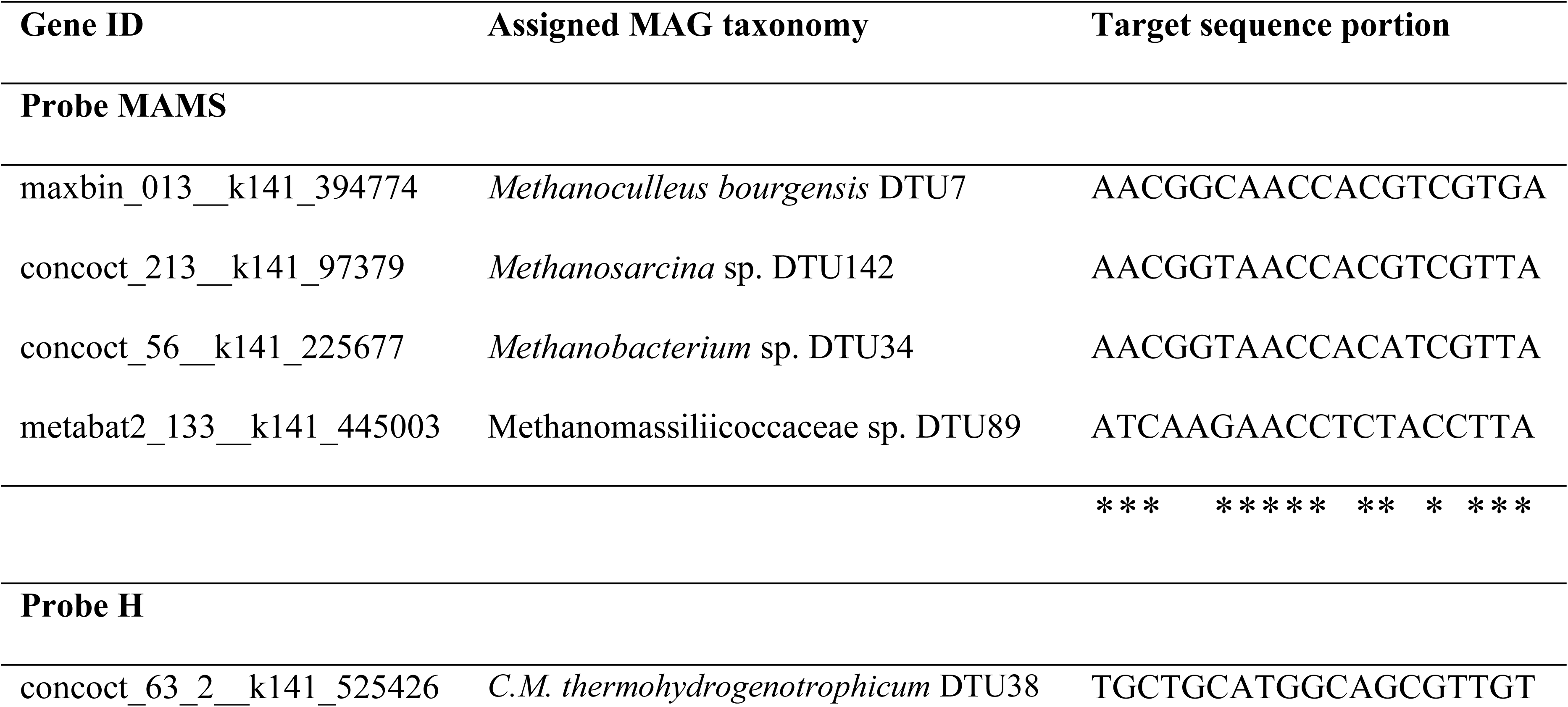
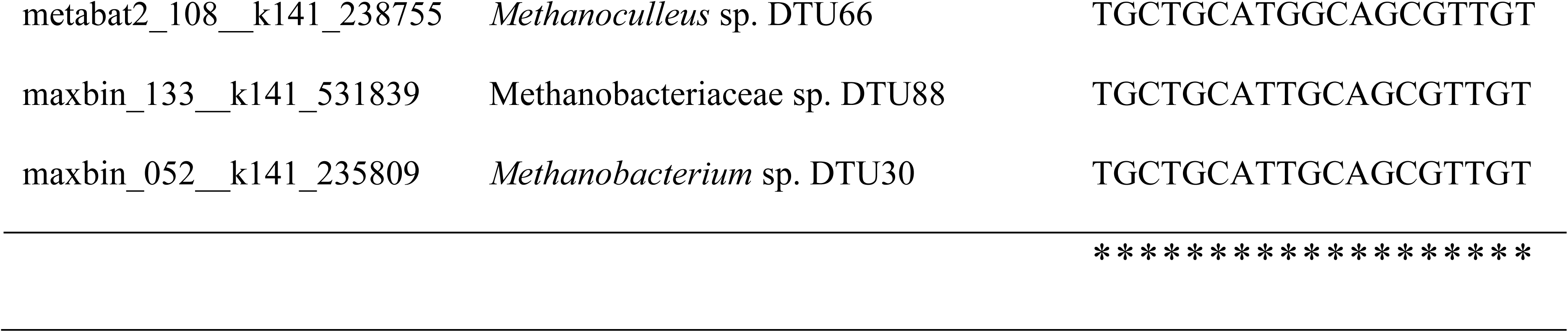
Multi-alignment for the probes design of the most abundant acetoclastic, hydrogenotrophic, or methylotrophic methanogens (probe MAMS), and the most abundant hydrogenotrophic methanogens (probe H) in the mixed culture fed with acetate and supplemented with polyaniline-coated plastic materials. The species names refer to Giangeri and colleagues^26^. The green asterisks mark the degenerate bases introduced in the probes to account for sequence variability and increase the likelihood of effectively targeting the selected microorganisms.

**Table 2.**
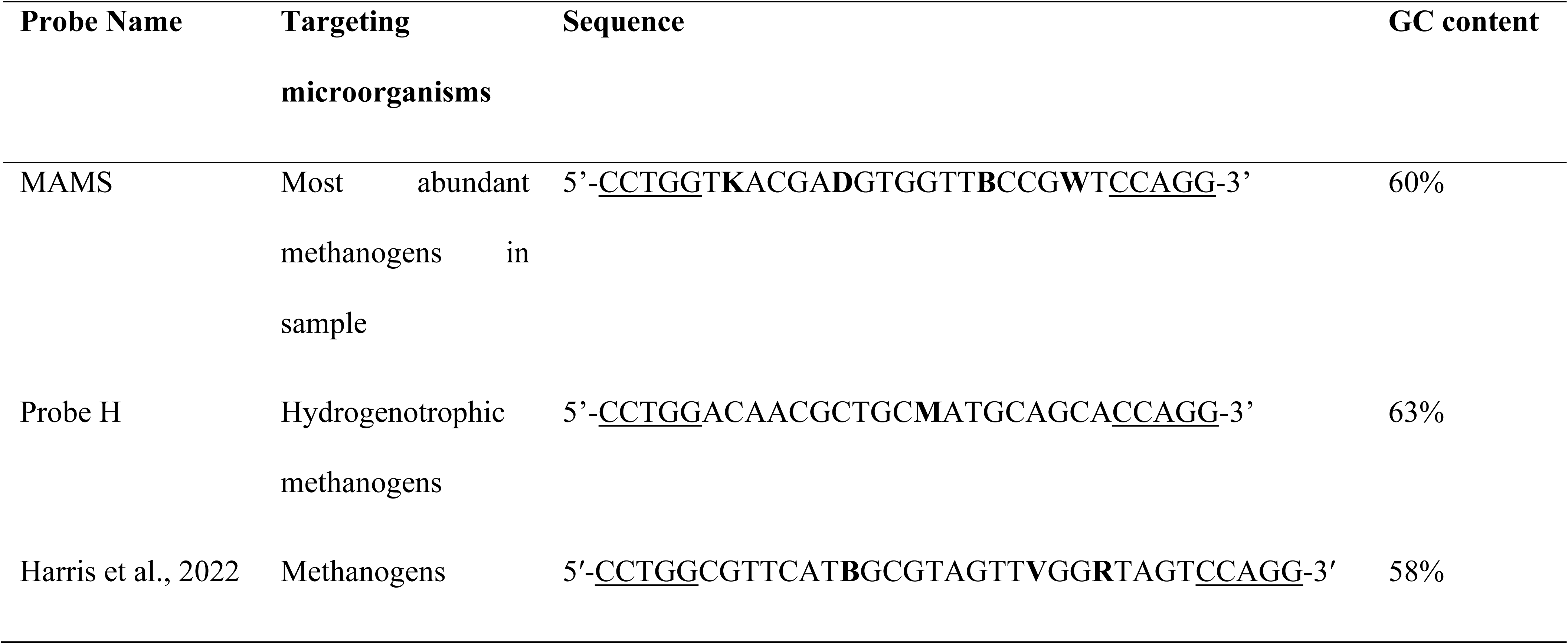
Description of probes tested in this work. Probe MAMS was designed on the *mcrA* multi-alignment of the most abundant methanogens in sample. Degenerate IUPAC bases were introduced to account for sequence variability among the different methanogens This design enabled the probes to hybridize effectively across diverse methanogens despite sequence mismatches, enhancing its inclusivity and binding efficiency. Underlined bases represent the stem region of the molecular beacon, which forms the hairpin structure and does not participate in target hybridization.

### 2.3 FISH-TAMB probes preparation and experimental validation

To form the FISH-TAMB, a 9-arginine residues (R9, [NH_2_]RRRRRRRRR[COOH], SKU: PEP95UNMOD, HPLC purified, ThermoFisher Scientific, USA) was used as cell penetrating peptide (CPP)^20^. Different MB/CPP ratios were tested (1:5, 1:10, 1:20, 1:30, 1:50). The mixtures were incubated for 30 min at 37 °C using a thermomixer (Eppendorf ThermoMixer^®^ C, Eppendorf, Hamburg, Germany) and run in 1% agarose gel (agarose, BioReagent, for molecular biology, low EEO, CAS No. 9012-36-6, Merck, Denmark) to evaluate the correct ratio for fluorescence disappearance. CPPs surround the MBs and quench the fluorescence, thus the correct ratio was selected based on the complete fluorescence quenching observed at 1:20 MB/R9 (Supplementary Data S1). FISH-TAMB stock solutions (2000 µM R9 and 100 µM MB) were stored at -20 °C in RNase-free, DNase-free water for daily use and in 1 mM Tris buffer (pH 7.4) for long term storage (Supplementary data S1).

To verify whether the formed FISH-TAMB could penetrate the microbial cell and the fluorescence signal could be distinguished from the background noise, experimental validation was performed. A culture of *Methanosarcina barkeri* DSM800 (DSMZ-German Collection of Microorganisms and Cell Cultures GmbH, Germany) was used as test, while *Actinobacillus succinogenes* 130Z (culture obtained from our laboratory)^31^ as negative control (Supplementary Data S1). Cells were concentrated by centrifugation at 7,000 g for 2 min and supernatant was removed to reach 2×10^8^ cells/mL. BactoBox (SBT Instruments, Herlev, Denmark) was used to precisely assess the number of viable cells (Bactobox threshold: 5000-10000 cells/mL in a dilution 1:10). For the test reactions, 1 µL of concentrated cells and 1 µL of FISH-TAMB stock solution were dissolved in 98 µL Dulbecco’s phosphate buffered saline 1X (DPBS, Merck, Denmark). For the positive controls, 1 µL concentrated cells and 40 pmol MB were dissolved in 98 µL DPBS 1X. To determine the background noise of both MB and FISH-TAMB, 40 pmol and 1 µL stock solution, respectively, were added to 100 µL DPBS 1X. All reactions were carried out at 37 °C for 30 min, hence transferred to a multi-well plate to analyze the fluorescent signal at 520 nm (6-FAM ex/em 490/517 nm).

### 2.4 Isolation of bacteria and labeled methanogens

Cells were collected in 24 mL volumes from the mixed microbial community supplemented with acetate and concentrated to reach a final concentration of approximately 2×10^8^ cells/mL in DPBS 1X, counted with BactoBox. After vortexing for 10 s at 1600 rpm, the concentrated sample was observed at the microscope (B-510LD4 LED Fluorescence Microscope, OPTIKA© Srl, Italy) to assess the presence of aggregates. Since the isolation was applied to single cells, gentle sonication was performed to break cell aggregates without damaging the cells. Briefly, three cycles of 10 s at 15-22 W were applied with UP400St Powerful Ultrasonicator (Hielscher Ultrasonics GmbH, Teltow, Germany). The labelling occurred inside an anaerobic chamber, and 1 µL FISH-TAMB stock solution was added to 99 µL concentrated cells. The reaction was performed for 30 min at 37 °C in the thermomixer, shaking at 300 rpm for 10 s every 3 min to avoid prolonged sedimentation of cells. 10 µL labeled samples were analyzed with fluorescence microscopy to assess the labeling efficacy at ex/em 490/520 nm. To evaluate methanogens viability, the sample was examined with UV filter for visualizing the coenzyme F420 fluorescence emission when excited at 420 nm.

B.SIGHT single-cell dispenser (CYTENA GmbH) was used for isolation inside an anaerobic glove box. For the co-cultures, after determining the background noise to set the instrument operational range, labeled methanogens were selected based on their fluorescence signal at 520 nm (instrument fluorescence filter characteristics: 550 nm ±93 nm bandwidth) and deposited into Nunc™ MicroWell™ 96-well plates. For co-cultures, a random cell from the microbial community was selected using cell dimension (1-3 µm) as sole stringent parameter and overlaid onto the plated methanogens. For isolations only (66 wells), the fluorescence was not considered, and one single cell was deposited per each well based on dimension (1-3 µm). Sealing films (TopSeal-A PLUS, PerkinElmer, Waltham, MA, United States) were used to close the plates to avoid spilling during shaking incubation or cross-contamination during cultivation. Anaerobic conditions were maintained using Oxoid™ AnaeroGen™ Compact 2.5 L gas generators (ThermoFisher Scientific, Denmark) in sealed boxes, kept in a shaking incubator at 37 °C and 105 rpm (IKA™ KS4000 I Shaker Incubator, ThermoFisher Scientific, Denmark). Single-dispensed microorganisms and co-cultures were named according to the well ID in the plate. A graphical overview of the entire method is reported in Figure 1.

**Figure 1.**
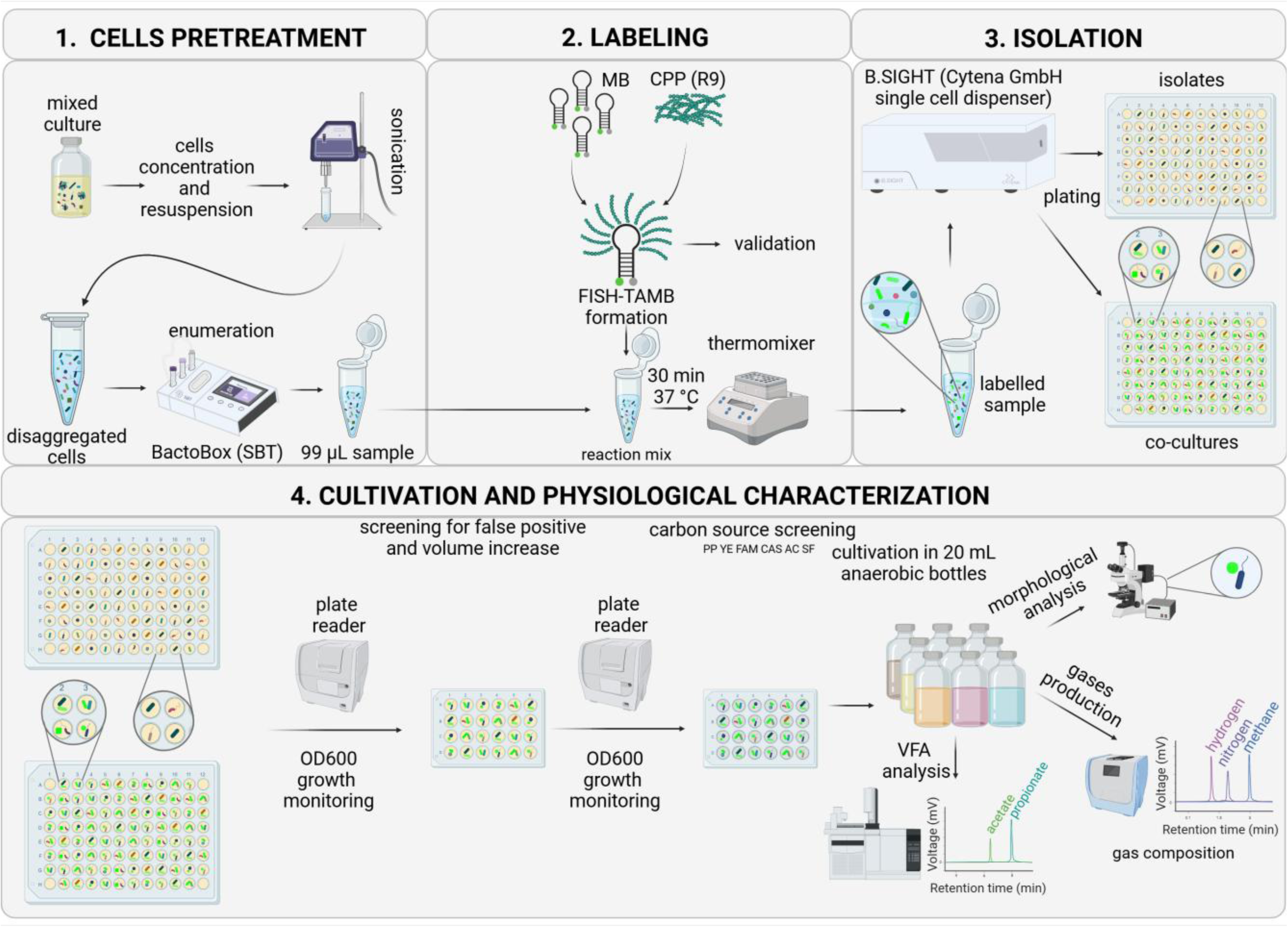
Schematic workflow for the isolation and characterization of microbial strains method. The figure summarizes the experimental steps, including initial enrichment, isolation, and characterization using different growth media supplemented with specific carbon sources. 1. During pretreatment, cells were concentrated and sonicated at low frequency to disrupt microbial aggregates. 2. In the labeling step, cells were incubated with FISH-TAMB probes targeting the most abundant methanogens in the mixed culture and subsequently plated using a single cell dispenser. 3. In the isolation step, co-cultures were obtained by plating one targeted methanogen and one random cells form the mixed culture, in the same well of a 96-well plate. 4. During characterization, cells were screened for their preferred carbon source for medium optimization, sequenced to identify the microbial members and biochemical data were collected. DPBS 1X is Dulbecco’s phosphate buffer diluted to a final concentration of 1X, MB stands for molecular beacon, CPP (R9) are cell-penetrating peptides, specifically a strand of nine arginines, proteose peptone (PP), yeast extract (YE), fatty acid mixture (FAM), bacto-casamino acids (CAS), acetate (AC), sludge fluid (SF) are the carbon sources and nutrients used in the characterization experiments. SEM is the scanning electron microscopy, and VFA are volatile fatty acids.

### 2.5 Tailored medium preparation and cultivation of pure cultures and co-cultures

To sustain growth, a tailored medium was defined by merging media DSM119, DSM120, DSM1523, DSM287, and 119b. The resulting medium (medium M1) is detailed in Supplementary file S2. Microbial growth in multi-well plates was monitored at OD600 using Synergy H1 plate reader. Two growth screenings were performed, monitoring every five days for 30 days. The composition of all media M1-M11 is reported in Supplementary Data S2. A total of 644 co-cultures were established in medium M1, each consisting of one labelled methanogen and a randomly selected microorganism from the mixed culture. Additionally, 66 random single-dispensed microorganisms were also cultivated in medium M1 (Supplementary Data S2).The threshold used to discriminate actively growing from lag-phase cultures was OD ≥ 0.05, as reported in a previous study^32^ (Supplementary Data S3). Cultures exceeding this threshold were transferred to 24-well plates (2 mL volume) in medium M1 for confirmation, aiming to scale up culture volume. During the 24-well plate stage, 20 µL from each growing co-culture were also used to set up a carbon source separation experiment in 96-well plates (Supplementary data S4). This analysis was designed to identify the catabolic preferences of the heterotrophic bacteria. A similar workflow was followed during the second screening of the remaining 434 wells. Like the first screening, samples were initially transferred from 96-well to 24-well plates,

### 2.6 Metagenomics for single-dispensed microorganisms and co-cultures characterization

The mixed culture fed with acetate and supplemented with polyaniline(PANI)-coated plastic materials was sequenced at the 6^th^ generation, and results were originally reported in Giangeri and colleagues^26^. At the 9^th^ generation, the culture was split in two and the PANI-coated plastic materials were only added in one of the sub-cultures. The isolation described in section 2.4 was performed from the 9^th^ generation culture with PANI-coated plastic materials. The two cultures were re-sequenced at the 12^th^ generation to evaluate the long term effect of conductive materials on the structure of the microbial community. Of the 10 mL working volume per each culture, 5 mL were used for DNA extraction. The Genomic DNA was isolated and purified using the DNeasy PowerSoil® (QIAGEN 181 GmbH, Hilden, Germany) following the manufacturer’s protocol. DNA quantification was performed using Qubit4 fluorometer (Life Technologies, Carlsbad, CA). Illumina libraries were prepared with the Nextera DNA Flex Library Prep kit (Illumina Inc., San Diego CA) and sequenced on the Illumina NovaSeq platform, producing 150 bp paired-end reads at the NGS sequencing facility of Shanghai Meiji Biomedical Technology Co., Ltd (Shanghai, China). Raw sequencing data were analyzed as previously described^26^.

### 2.7 Analytical methods

Analytical methods, including the monitoring of methane, hydrogen, and volatile fatty acids (VFA) production were previously described^33^. Briefly, methane was analyzed using a Thermo Fisher TRACE 1310 gas chromatograph (GC) with a thermal conductivity detector and helium as the carrier gas. Total volatile fatty acids (TVFA) were quantified using an Agilent 7890A GC with a flame ionization detector and helium carrier gas, analyzing a range of acids and alcohols. pH levels were monitored using a FiveEasy Plus Benchtop FP20 (Mettler Toledo, CH) for the initial buffered medium (between pH 7 and 7.2) and at the end of each batch to evaluate any drastic change. No batch culture experienced considerable pH changes. For tryptophan quantification, 1.5 mL samples were collected every 4 hours during the first 24 hours and then every 24 hours for 7 days from two cultures: one supplemented with bacto-casamino acids alone, and the other with both bacto-casamino acids and acetate. Samples were immediately centrifuged at 15’000 rpm for 1 min to separate cells and debris and the supernatant was stored at -80 °C. To concentrate and remove proteins from the supernatant, samples were lyophilized and resuspended in 150 uL final volume of cold methanol:milliQ water 4:1. Samples were kept at -20 °C for 20 minutes and then centrifuged at 15’000 rpm at 4 °C for 10 minutes. The clarified supernatant was filtered through a 0.22 μm PVDF syringe filter and stored at −80 °C until analysis. To carry out targeted liquid chromatography–tandem mass spectrometry (LC-MS/MS), a protocol was adapted from Ziesack and colleagues^34^. For LC-MS/MS analysis, Agilent 1260 Infinity HPLC system equipped with an Agilent ZORBAX Extend-C18 column (50 x 2.1 mm; particle size, 1.8 µm; flow rate, 0.45 ml/min; solvent A, double-distilled water [ddH2O]-0.1% [vol/vol] formic acid; solvent B, acetonitrile-0.1% [vol/vol] formic acid; injection volume 10 uL) connected to an Agilent 6530 accurate-mass quadrupole time of flight (Q-TOF) instrument. The following gradient was used (time/minute, percent B): 0, 2; 3, 50; 5, 98; 6, 98; 6.1, 2; 7, 2. Tryptophan was detected in positive electrospray ionization (ESI+) mode using a targeted MS/MS scan with a precursor ion at m/z 205.09 and product ion at m/z 188.07 (collision energy: 15 eV), scanning a mass range of m/z 50–250. Calibration curves were constructed using ion chromatograms (EICs), and quantification was based on peak area. Data analysis was performed automatically using the MassHunter Workstation software. Matrix-matched standards were used to ensure accuracy with a dilution series from 1 uM to 100 uM.

### 2.8 Statistical analysis

Descriptive statistics were performed for all variables, with mean values and standard deviations calculated. Genomic data analysis utilized the stats.sh tool from the BBMap^35^ suite, while alignment of sequencing reads to a co-assembled metagenome (contigs ≥1000 bp) using Bowtie2 (v2.5.4) was statistically evaluated using samtools^36,37^ stats (SAMtools v1.21).

## 3. Results

### 3.1 Fluorescence-based screening of methanogens and co-culture growth dynamics

The isolation and characterization strategy workflow is presented in Figure 1. To test the specificity of the FISH-TAMB probes, the cells were identified by fluorescence microscopy. The F_420_-reducing hydrogenase of methanogens emits fluorescence when excited at 420 nm and this is a distinguishing feature of methanogenic archaea used for their identification and quantification. It was demonstrated that the constructed probes exclusively targeted methanogens. Indeed, after hybridization, nearly all methanogenic cells within the mixed culture emitted when excited both at 385 nm (although suboptimal excitation for the F_420_) and 490 nm (Figure 2), confirming the specificity of the constructed probes for methanogens and preservation of cell viability^38^. Among the three probes tested (Supplementary Data S1), MAMS probe was selected for the isolation step due to its ability to target methanogens with different metabolic traits (acetoclastic, hydrogenotrophic, and methylotrophic). Unlike the broadly targeting probe by Harris and colleagues^20^, or probe H, specific for hydrogenotrophic archaea, MAMS provided a more versatile targeting approach.

**Figure 2.**
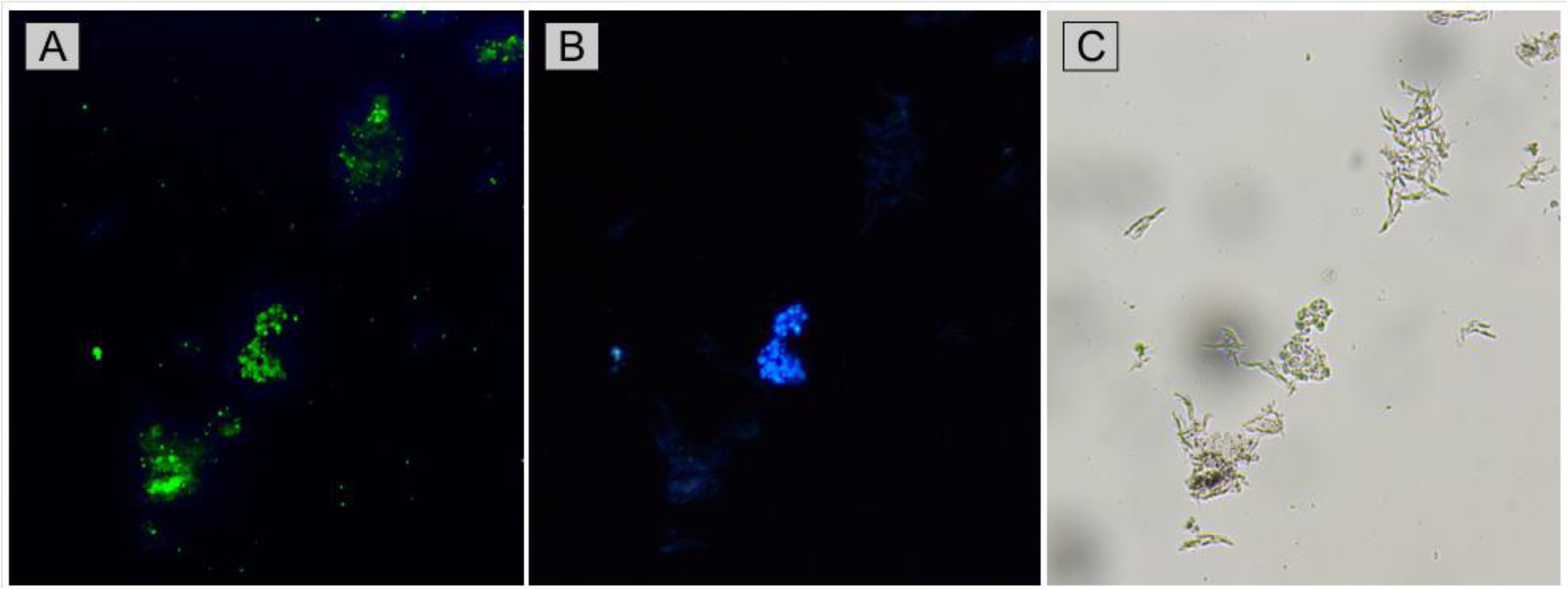
Evaluation of FISH-TAMB “MAMS” probe specificity and methanogenic activity using fluorescence microscopy. Filter with ex/em 490/520 nm, was used to evaluate MAMS probe hybridization, encompassing both acetoclastic and hydrogenotrophic methanogens, confirming its broad specificity across key CH_4_-producing pathways (A); filter with ex/em 385/425 nm was used to evaluate the viability of methanogens due to the autofluorescence of coenzyme F420 (B); a brightfield image of the mixed community was also captured to capture the overall microbial composition of the sample, highlighting the presence of both labeled and non-labeled bacteria within the mixed community (C).

From the total 644 established wells, in the first screening of 276 cultures, 44 exceeded the OD600 ≥ 0.05 threshold and were transferred to 24-well plates for further validation^32^. Ultimately, growth was confirmed in 13 of the 44 reinoculated co-cultures, which were then transferred to 20 mL batch bottles containing 10 mL of medium M1 for further analysis. According to the results of the carbon source separation experiment, cultures were transferred to medium M2, with each batch bottle containing the preferred carbon source of each culture. (Figure 3 – left panel, and Supplementary Data S4). The second screening, on the remaining 368 wells, yielded 65 actively growing cultures. Of these, 13 co-cultures and 10 single-dispensed microorganisms demonstrated growth and were subjected to the carbon source separation experiment. The successful co-cultures and single-dispensed microorganisms were directly transferred to 20 mL batch bottles containing 10 mL of M2 supplemented with their optimal carbon source, bypassing the transfer in carbon-rich medium M1 (Figure 3 – right panel and Supplementary Data S4). In total, in the first screening, 16% of the wells exhibited growth, 70% of which appeared to be false positives or underwent early extinction. In the second screening, 9% of the cultures showed growth, with 65% similarly classified as false positives or experiencing early extinction^39^. These results highlight the challenges of isolating actively growing co-cultures while ensuring reliability and minimizing false positives.

**Figure 3.**
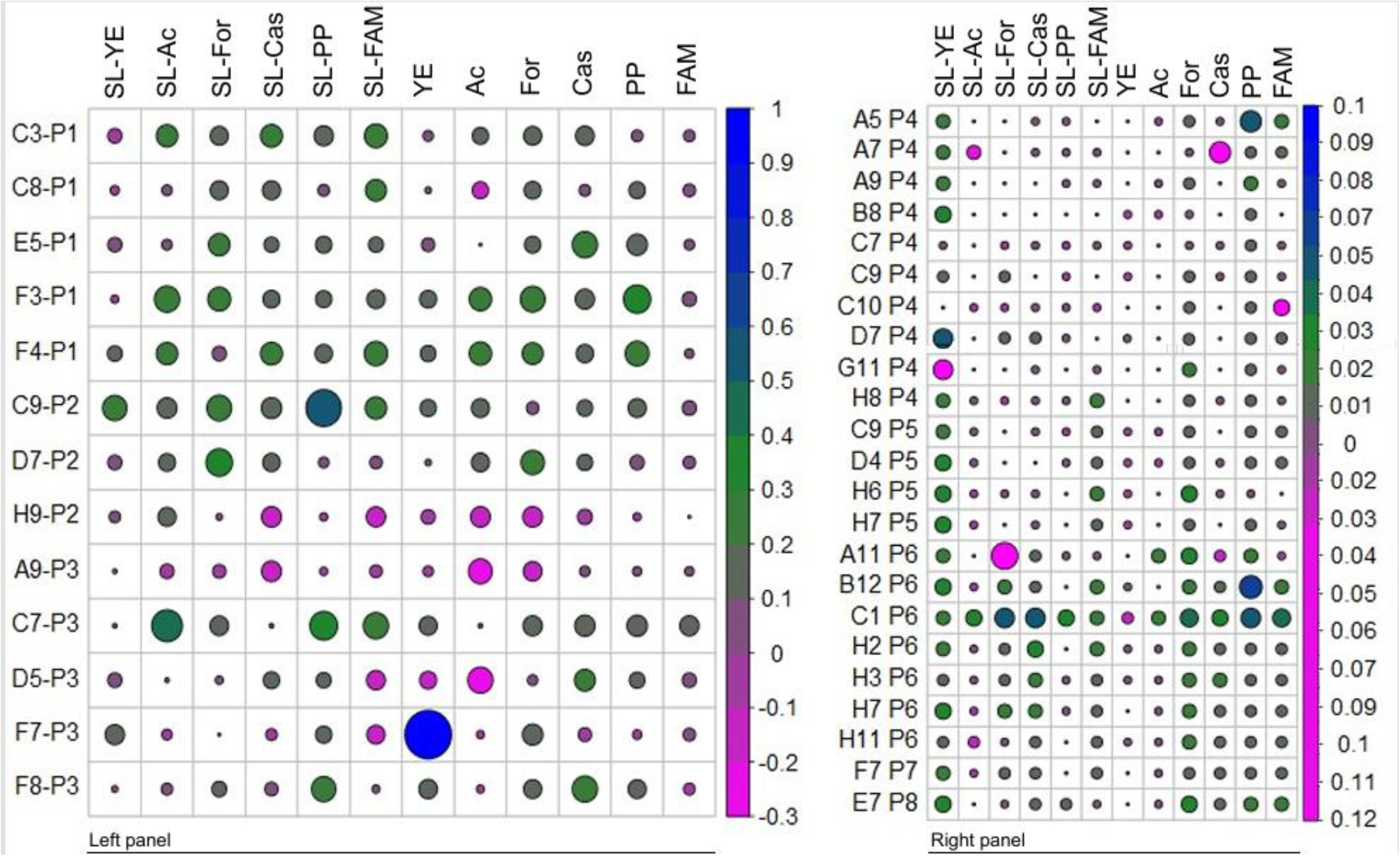
Differential growth profiles of single-dispensed microorganisms and co-cultures across diverse carbon sources. The single-dispensed microorganisms and co-cultures obtained from the first screening (left) and from the second screening (right) were tested over six different carbon sources: yeast extract (YE), acetate (Ac), formate (For), bacto-casamino acids (Cas), proteose peptone (PP), and fatty acids mixture (FAM), in the presence and absence of autoclaved filtered sludge fluid (SL). In both tables, results were normalized by subtracting the values measured for blank. Circle sizes represent the OD absolute values, allowing visual comparison of growth across treatments, including instances where OD decreased relative to the blank. The results highlight distinct substrate utilization patterns, providing insights into the nutritional requirements and interactions of the isolated strains.

### 3.2 Sequential screening and media adjustments to enhance sustained methane production in co-cultures

Following cultivation of co-cultures in batch bottles, archaeal growth was monitored indirectly by measuring CH_4_ production. The experimental design involved a sequential transfer of cultures through a series of media, each with specific compositional adjustments, intended to optimize conditions for sustained methanogenesis and to elucidate metabolic dependencies within the co-cultures. The rationale for each media transition, as well as the observed outcomes, are summarized in Table 3. Co-cultures obtained from the first screening (plates P1-P3), inoculated in rich medium M1, and monitored for 30 days, showed no CH_4_ production. After two weeks, cultures were transferred to medium M2 supplemented with each culture’s preferred carbon source, to ensure best growth conditions (Supplementary Data S4). Figure 3 provides an overview of the carbon sources used and sludge content details are reported in Supplementary Data S5. In medium M2, a transient increase in CH_4_ production was observed starting from day 6 (Figure 4, Supplementary Data S5), although the accumulation of H_2_ and CO_2_ indicated that bacterial growth was favored over archaeal metabolism and measured trace CH_4_ was attributed to residual acetate in the sludge. To better support methanogens, cultures were split between M3 and M4. M3 contained acetate and yeast extract, while M4 contained only acetate and replaced sulfate salts with chloride salts, following DSMZ recommendations for methanogen cultivation (Supplementary Data S2). Indeed, in medium M4, sustained CH_4_ production was observed first in co-culture E5-P1(having acetate and bacto-casamino acids as carbon sources), then in co-culture F4-P1 (having acetate and proteose peptone as carbon sources) (Figure 4). Aggregates visible to the naked eye formed in these cultures. In medium M3, the same two co-cultures started producing CH_4_ with a 14-day delay.

**Table 3.** Experimental media design and observed outcomes for testing methanogenic activity and microbial interactions in defined co-cultures. A series of nine media (M1–M9) were developed to investigate how different nutrient regimes and electron acceptors shape CH_4_ production and community dynamics in anaerobic co-cultures. M1 provided broad nutritional support but failed to induce methanogenesis. Media M2–M4 introduced defined carbon sources and progressively removed sulfate in favor of chloride salts, leading to increased and sustained CH_4_ production, particularly in media containing acetate. M5 tested methanogenesis in the absence of acetate, revealing conditionally stable CH_4_ production in select communities. M6–M9 explored amino acid– and proteose peptone–based media to identify syntrophic partners supporting key methanogens (E5-P1 and F4-P1), with varying degrees of CH_4_ persistence and biomass aggregation. These media enabled the functional dissection of microbial interactions and the identification of minimal conditions supporting syntrophic methanogenesis.

| **Medium** | **Components and adjustments** | **Rationale for use** | **Observed outcome** |
|---|---|---|---|
| **M1** | Rich medium | Broad nutritional support for initial co-culture establishment | No CH<sub>4</sub> detected after 30 days |
| **M2** | Targeted carbon source per co-culture | Promote cooperation by nutrients limitation and stimulate methanogenesis | Transient CH<sub>4</sub> detected; H<sub>2</sub>/CO<sub>2</sub> accumulation favored bacteria over archaea |
| **M3** | Acetate + yeast extract; same minerals as M2 | Enhance methanogen survival with preferred substrates | Delayed CH<sub>4</sub> production (14 days); black Methanosarcina-like packets observed (FeS formation) |
| **M4** | Acetate only; chloride salts replace sulfate | Favor methanogens by removing sulfate and using chloride (per DSMZ) | Sustained CH<sub>4</sub> in E5-P1 and F4-P1; visible Methanosarcina-like packets |
| **M5** | Chloride salts; no acetate | Test acetate-independent methanogenesis and confirm chloride preference | Initial CH<sub>4</sub> ceased (likely due to acetate carryover); higher CH<sub>4</sub> in select co-cultures (C9-P4, D4-P5, H6-P5, H7-P5, H3-P6) |
| **M6** | Bacto-casamino acids only | Identify syntrophic partners compatible with E5-P1 | Transient, low CH<sub>4</sub>; production ceased after reinoculations (attributed to acetate carryover) |
| **M7** | Proteose peptone and sterilized sludge fluid | Identify syntrophic partners compatible with F4-P1 | Sustained CH<sub>4</sub> production observed |
| **M8** | Proteose peptone (sludge-free) | Test methanogen use of proteose peptone by-products without acetate | CH<sub>4</sub> detected |
| **M9** | Proteose peptone + acetate (sludge-free) | Assess combined effect of proteose peptone and acetate | CH<sub>4</sub> detected |

**Figure 4.**
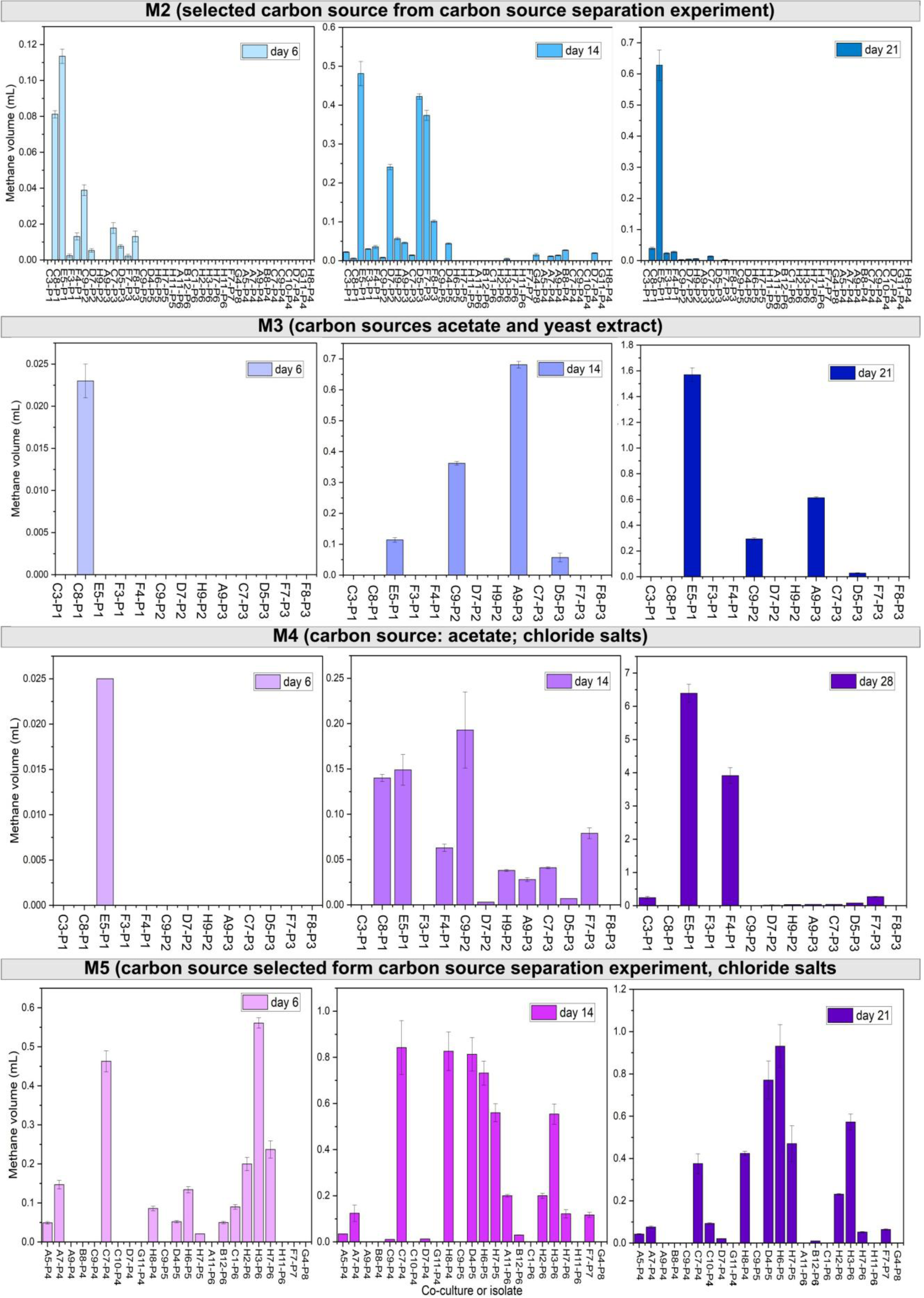
Kinetic profiles of methane production from the single-dispensed microorganisms and co-cultures in the different media tested over a 21-day period. CH_4_ accumulation was measured from day 6 to day 21, highlighting temporal changes in CH_4_ production for each condition. Results revealed distinct activity patterns and synergistic effects in specific co-cultures compared to individual isolates, providing insights into the role of community composition and media formulation in shaping the efficiency and timeline of CH_4_ generation.

After initial medium adjustments using the plates from the first screening (P1-P3), co-cultures from the second screening (plates P4-P8) were directly reinoculated in medium M5, which excluded acetate and contained chloride salts (Supplementary Data S2). The carbon sources for each co-culture were selected based on the results of the carbon source separation experiment. Although initial CH_4_ production was observed in multiple cultures, it soon ceased, likely due to the presence of sterile sludge containing residual acetate, as well as other nutrients. However, higher CH_4_ production (1.5-3.8 mmol·L^-1^·day^-1^) was detected in co-cultures C9-P4, D4-P5, H6-P5, H7-P5, and H3-P6 (Figure 4).

To identify syntrophic partners, non-methanogenic cultures displaying visible growth were combined with either E5-P1 (with bacto-casamino acids and acetate) or F4-P1 (with proteose peptone and acetate) based on their respective growth on bacto-casamino acids or proteose peptone. These combinations were tested in M6 (containing bacto-casamino acids) with E5-P1 merged with D7-P2, F8-P3, H8-P4, and C1-P6, and M7 (containing proteose peptone and sterilized sludge) with F4-P1 merged with F3-P1, C9-P2, B12-P6, and H7-P6. Both media contained iron sulfate (FeSO_4_·7H_2_O). While small amounts of CH_4_ (2 mmol·L^-1^·day^-1^) were produced with bacto-casamino acids, sustained CH_4_ production occurred only with proteose peptone. After three reinoculations, CH_4_ production ceased in bacto-casamino acid cultures, suggesting that the initial CH_4_ production was due to the acetate or sludge carry-over from the initial E5-P1 culture. To further investigate the effect of acetate and proteose peptone on CH_4_ production, cultures were inoculated into two sludge-free media: medium M8 (proteose peptone alone) and medium M9 (proteose peptone with acetate, Supplementary Data S2). CH_4_ production was detectable in both, indicating methanogens could utilize by-products of degraded proteose peptone (Figure 5). The following co-cultures and combinations were selected for DNA sequencing: E5-P1, F3-P1, F4-P1, C9-P4, D4-P5, F8-P3+E5-P1, H7-P6+F4-P1, and B12-P6+F4-P1. This sequential and rationale-driven approach to media adjustment allowed for the identification of conditions and microbial partnerships that promote sustained methanogenesis in co-cultures.

**Figure 5.**
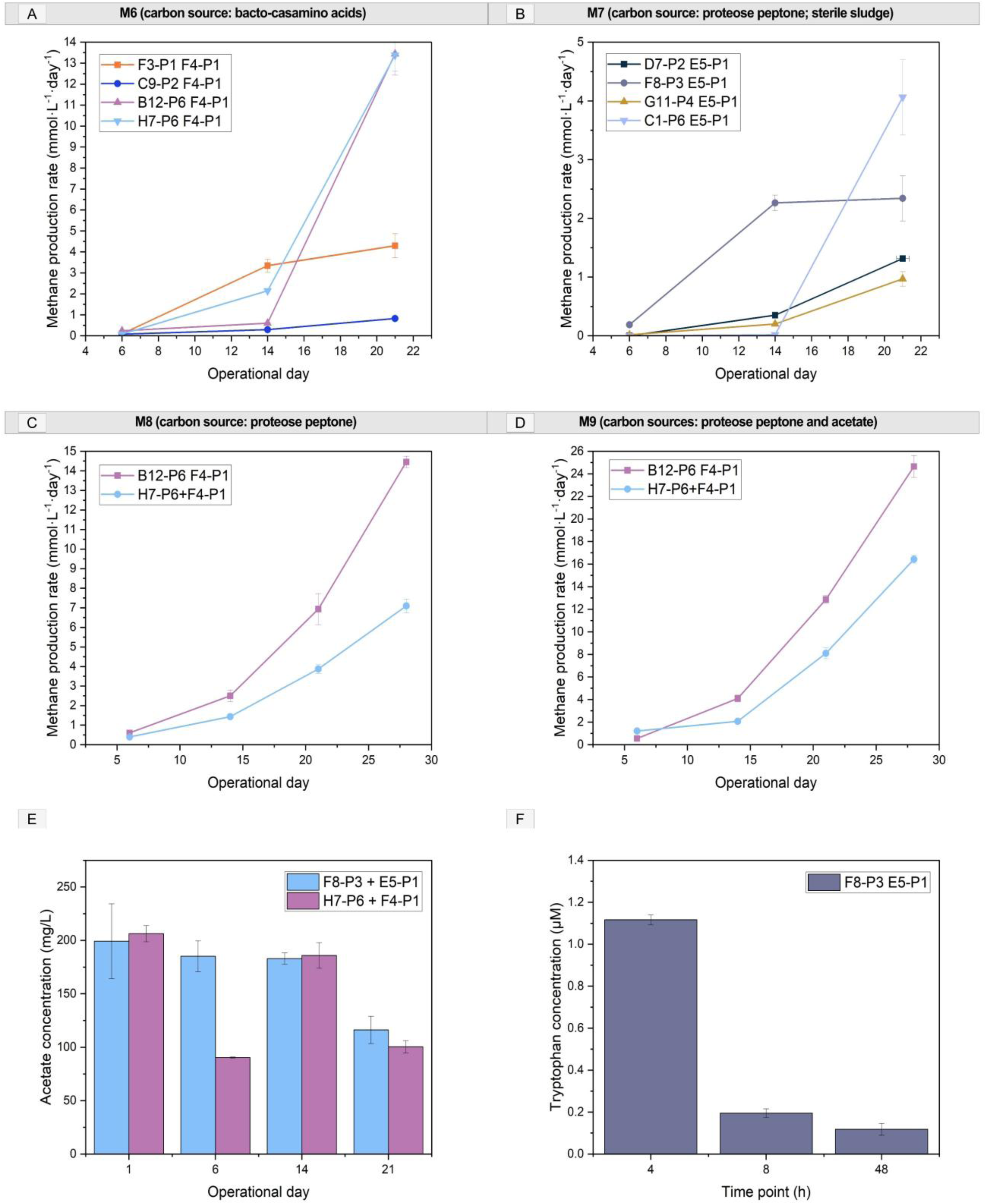
Temporal profiles of methane production and metabolite dynamics across microbial cultures cultivated on proteose-rich media. Panels A–D show methane production rates for selected microbial combinations grown in different media: (A) bacto-casamino acids (M6), (B) proteose peptone and sterile sludge (M7), (C) proteose peptone (M8), and (D) proteose peptone with acetate supplementation (M9). Cultures were sampled weekly over a 28-day period. Panel E presents acetate concentration profiles in two consortia: F8–P3 E5–P1 (carbon source: bacto-casamino acids) displays a progressive decrease, consistent with acetate consumption, while H7–P6 F4–P1 (carbon source: proteose peptone) exhibits fluctuating concentrations, suggesting concurrent production and consumption of acetate. Panel F shows tryptophan concentrations in culture F8–P3 E5–P1 supplemented with acetate, measured at 4, 8, and 48 hours post-inoculation. Error bars indicate standard deviations from biological replicates (n = 3). These results illustrate distinct methane production trajectories and dynamic substrate utilization patterns shaped by specific microbial pairings and nutrient inputs.

### 3.3. Comparative sequencing of methanogenic co-cultures: Role of different carbon sources on microbial growth

A summary of the sequenced co-cultures is showcased in Table 4. E5-P1, showing the highest CH_4_ production, F4-P1 with lower CH_4_, and F3-P1 with the highest turbidity, were selected for the first sequencing batch. After two months, a second batch of cultures was sequenced, including F3-P1, F4-P1, F8-P3+E5-P1, H7-P6+F4-P1, and B12-P6+F4-P1. The results obtained from genome reconstruction evidenced the presence of the same microorganisms, with different relative abundances, in all the sequenced samples. Specifically, *Paraclostridium bifermentans* DTU1, *Aminobacterium* sp. DTU2, and *Methanosarcina barkeri* DTU3 were identified and had an Average Nucleotide Identity (ANI) over 99% with three metagenome-assembled genomes (MAGs) previously identified in the mixed culture used for the isolations (Supplementary Data S6, S7, and Giangeri and colleagues^26^). Across the two sequencing events, conducted 60 days apart, the proportions of species remained stable during transfers (Supplementary Data S7 and Figure 6). The three-culture system showed different behavior according to the carbon source supplemented. When proteose peptone was the sole carbon source, *Aminobacterium* sp. DTU2, an amino acids and peptides degrader, was the most abundant in the sample (relative abundance 75-90%, Figure 6, Supplementary Data S7), while *M. barkeri* DTU3 and *P. bifermentans* DTU1 showed similar relative abundances (7-12% and 3-12%, respectively). Acetate production was measured in the sample, indicating it was generated from amino acids degradation (Supplementary data S5). When both proteose peptone and acetate were supplemented in the system, *P. bifermentans* DTU1 became dominant, indicating its reliance on acetate as carbon source, and outcompeted *M. barkeri* DTU3. In contrast, when proteose peptone supplementation was halted and acetate was freshly added to the medium, *M. barkeri* increased significantly (from 0.4% in the first sequencing to 53.3% in the second sequencing). When bacto-casamino acids served as the sole carbon source, *Aminobacterium* dominated (86.1%), *P. bifermentans* considerably decreased, and *M. barkeri* was undetectable (Figure 6, Supplementary Data S7). Finally, when both bacto-casamino acids and acetate were provided, *M. barkeri* increased considerably in the three-culture system, almost outcompeting *P. bifermentans,* while *Aminobacterium* sp. DTU2 maintained its high relative abundance due to the supplementation of amino acids (Figure 6, Supplementary Data S7).

**Table 4.** Summary of sequenced co-cultures. Per each sequenced co-culture, the carbon source, the species identified, and their relative abundance (in brackets) is reported.

| **Co-culture name** | **Carbon source/s** | **Species and relative abundances (%)** |
|---|---|---|
| **First sequencing** |  |  |
| F3-P1 | Proteose petone + acetate | *Paraclostridium bifermentans* DTU1 (71.7%),<br>*Aminobacterium* sp. DTU2 (28.3%) |
| F4-P1 | Proteose petone + acetate | *Paraclostridium bifermentans* DTU1 (22.9%),<br>*Aminobacterium* sp. DTU2 (76.6%),<br>*Methanosarcina barkeri* DTU3 (0.4%) |
| E5-P1 | Bacto-casamino acids + acetate | *Paraclostridium bifermentans* DTU1 (3.9%),<br>*Aminobacterium* sp. DTU2 (68.8%),<br>*Methanosarcina barkeri* DTU3 (27.3%) |
| **Second sequencing** |  |  |
| F3-P1 | Proteose petone + acetate | *Paraclostridium bifermentans* DTU1 (67.9%),<br>*Aminobacterium* sp. DTU2 (32.2%) |
| F4-P1 | Only re-fed with acetate | *Paraclostridium bifermentans* DTU1 (11.1%),<br>*Aminobacterium* sp. DTU2 (35.7%),<br>*Methanosarcina barkeri* DTU3 (53.3%) |
| F8-P3+E5-P1 | Bacto-casamino acids | *Paraclostridium bifermentans* DTU1 (13.9%),<br>*Aminobacterium* sp. DTU2 (86.1%) |
| H7-P6+F4-P1 | Proteose peptone | *Paraclostridium bifermentans* DTU1 (7.1%),<br>*Aminobacterium* sp. DTU2 (90.6%),<br>*Methanosarcina barkeri* DTU3 (2.4%) |
| B12-P6+F4-P1 | Proteose peptone | *Paraclostridium bifermentans* DTU1 (12.6%),<br>*Aminobacterium* sp. DTU2 (74.5%),<br>*Methanosarcina barkeri* DTU3 (12.9%) |

**Figure 6.**
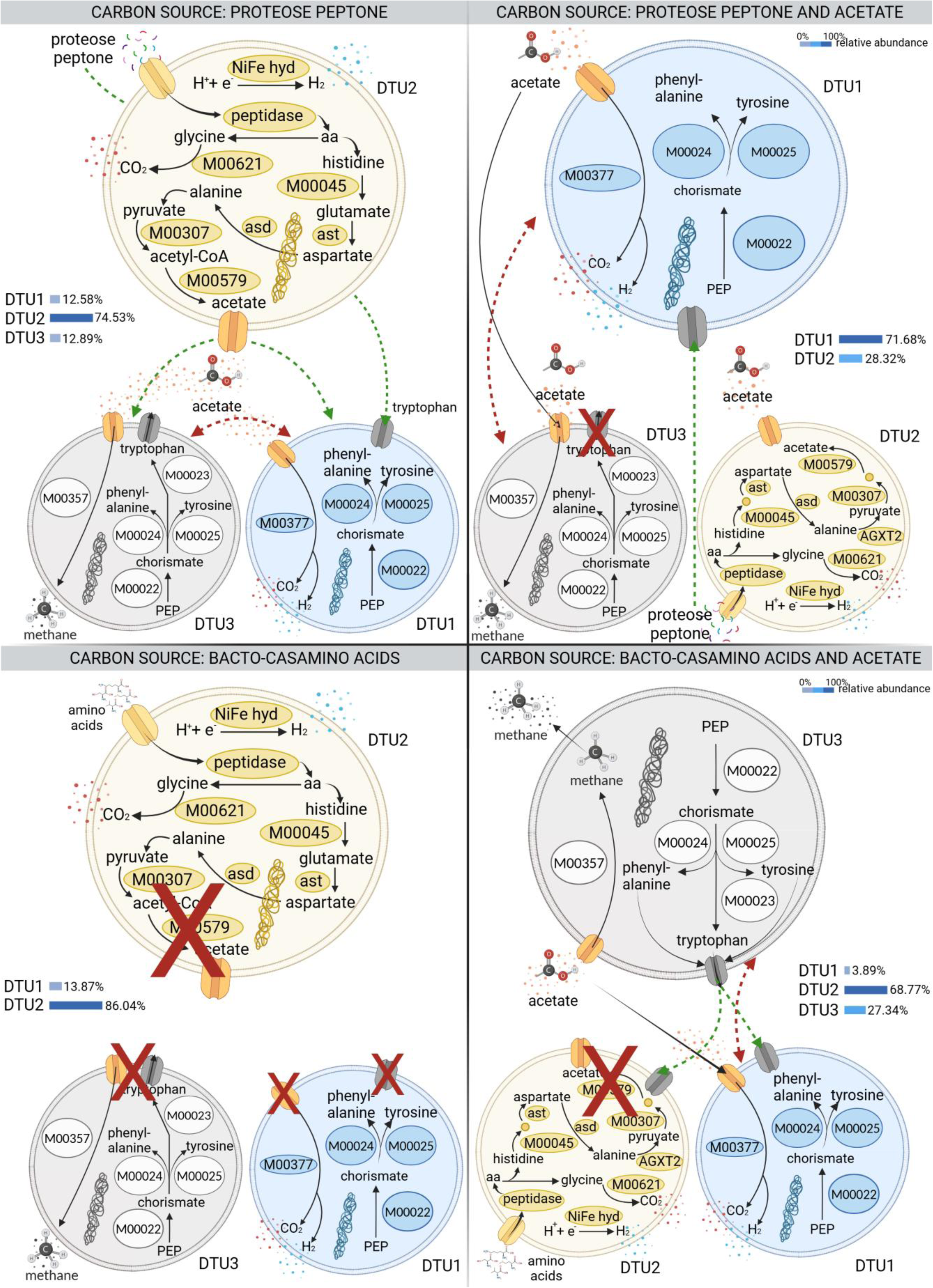
Interaction network and relative abundance profiles of the three microbial species growing in media supplemented with different carbon sources. Each panel represents the tri-culture system metabolic map and relative abundance of each MAG under different carbon sources: panel A. proteose peptone, panel B. proteose peptone and acetate, panel C. bacto-casamino acids, and panel D. bacto-casamino acids and acetate. The diagram depicts species interactions inferred from relative abundance dynamics and product detection, with green arrows indicating cooperation, while red arrows denote competition. Red crosses represent potentially inactive pathways as no product was identified in the cultures. This network provides a mechanistic overview of species interplay and its role in shaping community metabolism and CH_4_ generation.

The single-dispensed microorganisms and co-cultures were generated at the 9^th^ generation of a mixed culture previously sequenced at the 6^th^ generation. After splitting the culture into two batches at generation 9 (one with and one without conductive polyaniline-coated plastic pieces), both were re-sequenced at the 12^th^ generation. *M. barkeri* DTU3, barely detectable at the 6^th^ generation, increased to 18% relative abundance in the presence of conductive materials, while it remained low (0.26%) in the absence of these materials (Supplementary Data S6).

### 3.4 Functional genomic analysis of methanogenic communities and growth response to substrate modification

The presence of KEGG modules in the MAGs was analyzed to understand species’ metabolic properties and potential interactions. In *P. bifermentans* DTU1, four relevant modules for energy and amino acids production were identified: M00377 (Wood-Ljungdhal pathway), M00022 (phosphoenolpyruvate – PEP - to chorismate), M00024, and M00025(chorismate to phenylalanine – Phe) - and tyrosine – Tyr, respectively) (Supplementary Data S7).

*Aminobacterium* sp. DTU2 exhibited metabolic versatility, including an M20 peptidase (a zinc-dependent carboxypeptidase) and several modules: M00045 (histidine to aspartate), M00307 (pyruvate to acetyl-CoA), and M00579 (acetyl-CoA to acetate). The *ast*, *asd*, and *AGXT2* genes encode aminotransferases to facilitate amino acid interconversion and pyruvate formation, while M00621 enables glycine conversion to CO_2_. A NiFe hydrogenase is involved in proton reduction to H_2_ or *vice versa* (Supplementary Data S7). Together, these genes and pathways highlight the organism’s ability to interconvert amino acids and central metabolic intermediates effectively.

In *M. barkeri* DTU3, the following modules were identified: M00357 (acetate to CH_4_), M00567 (CO_2_ and H_2_ to CH_4_), M00022, M00023 (chorismate to tryptophan), M00024, and M00025 (Supplementary Data S7).

To evaluate growth differences, a fourth reinoculation was performed starting from 2×10^4^ cells/mL for the following cultures: E5-P1 (growing with bacto-casamino acids and acetate), F4-P1 (fed with proteose peptone and acetate), F3-P1 (fed with proteose peptone and acetate), F8-P3+E5-P1 (growing with bacto casamino acids only), and H7-P6+F4-P1 (fed with proteose peptone only). Additionally, since both *P. bifermentans* and *M. barkeri* seemed capable of consuming H_2_ and CO_2_, an additional test with B12-P6+F4-P1 (CO_2_ as sole carbon source + H_2_) was set up, though the results showed no CH_4_ production. Indeed, cell counts for this culture remained between 10,000–50,000 cells/mL after 21 days (Supplementary Data S5). All cell counts were then performed after 21 days. F3-P1, F4-P1, and H7-P6+F4-P1 reached around 1×10^6^ cells/mL, while E5-P1 (acetate + bacto-casamino acids) reached 6.6×10^5^ cells/mL, and F8-P3+E5-P1 (no acetate) showed limited growth (1×10^5^ cells/mL) (Supplementary Data S5).

Acetate production and consumption were measured in F8-P3+E5-P1 and H7-P6+F4-P1. In F8-P3+E5-P1, acetate dropped from 199 mg/L ± 35 mg/L to 116 mg/L ± 13 mg/L over 21 days. In H7-P6+F4-P1, acetate levels fluctuated between 100 mg/L and 200 mg/L, indicating both production and consumption. According to theoretical calculations, at least 300 mg/L of acetate should be produced every week from the proteose peptone degradation to corroborate the observed CH_4_ production (Supplementary Data S5).

To investigate metabolite exchange within the tri-culture system, tryptophan concentrations were quantified in cultures grown with bacto-casamino acids, with or without acetate supplementation. When acetate was provided, supporting the growth of *M. barkeri* DTU3, tryptophan was detected in the extracellular medium as early as 4 hours post-inoculation (1.12 µM ± 0.02 µM), followed by depletion by 8 hours (0.20 µM ± 0.02 µM) to 48 hours (0.12 µM ± 0.03 µM) (Figure 5, Supplementary Data S5). In contrast, in the absence of acetate, where *M. barkeri* was unable to proliferate, no detectable levels of tryptophan were observed throughout the 7-day incubation (Supplementary Data S5). Combined with the metagenomics data, these observations indicate that *M. barkeri* is the primary producer of extracellular tryptophan in the system. Considering that all samples were concentrated 10 times to obtain efficient quantification, the detection limit of the method (∼1 μM) limited quantification at later time points, likely due to complete metabolite uptake by co-cultured strains.

## 4. Discussion

### 4.1 Isolation strategy: advantages and limitations

The isolation strategy combined the use of FISH-TAMB probes with a single cell dispenser to label and isolate microbial species of interest, focusing on methanogens. This approach offers notable advantages and some limitations, which are important to consider for future applications. A key benefit is its compatibility with strictly anaerobic microorganisms, which require an oxygen-free environment. Indeed, while labeling strategies have been previously conducted in anaerobic chambers, isolation often relies on fluorescence activated cell sorting (FACS), exposing microorganisms to oxygen^40^. By using an equipment that fits in standard anaerobic chambers, the combined approach used in this study reduces costs and technical barriers.

The FISH-TAMB probes targeted the mRNA of the *mcrA* gene, a marker expressed by methanogens during exponential growth. The labeling relied on encapsulating the probes into peptides, enabling delivery inside the cells without disrupting culture conditions The dispenser can sort cells based on their size, shape, fluorescence, or combinations thereof. However, debris in environmental samples like sludge or manure complicates the process. Strategies such as increasing the abundance of target microorganisms may mitigate this issue, but further refinement is needed. It is important to distinguish between isolation and cultivation. While boosting the relative abundance of a target species improves isolation success, it does not guarantee effective cultivation, especially when competing with faster-growing species^41^. Finally, this study observed that growth on multi-well plates can result in a significant number of false positives, mainly due to the composition of the medium. In particular, the use of sterilized sludge led to the formation of particulates which contributed to the observation of false positives and highlights another critical parameter to consider, besides determining the number of isolation events to achieve^42^.

### 4.2 Tailor the medium for specific needs

In natural environments, microorganisms often rely on cooperative interactions for survival^43,44^. In isolation, however, they require nutrient-rich media. This explains why CH_4_ production varied in the diverse formulated media. Rich media M1 and, to a lesser extent M2, were designed to support growth but favored co-cultured bacteria over methanogens, leading to competition^39^ rather than cooperation.

This resulted in low CH_4_ production observed after 18 days, while CO_2_ and H_2_ accumulated as bacterial by-products. In contrast, the minimal medium M3, containing acetate (2 g/L) and yeast extract (0.5 g/L), encouraged microbial cooperation and sustained CH_4_ production. These observations highlighted the importance of nutrient availability in shaping microbial interactions. Methanogens growing in M3 medium likely benefited from metabolic by-products of co-cultured bacteria, suggesting cooperative dynamics^13,16^. All subsequent transfers diluted the cells, impairing growth when dilution was too high. Medium M4 further enhanced methanogen survival by substituting chloride salts for sulfates, avoiding toxic sulfide formation. After confirming that both media M3 and M4 showed sustained methanogen growth, medium M5 was designed by removing acetate to test metabolic dependencies, yet methanogens still produced CH_4_, indicating complex interspecies interactions^44–46^.

### 4.3 The medium composition controls the shift from competition to cooperation

Microorganisms exhibit diverse ecological interactions, ranging from cooperation to competition^47–53^. The repeated recovery of the DTU1–3 consortium across adjacent wells is likely due to low-level cross-contamination during cultivation in multi-well plates. Such cross-contamination is a known issue in high-throughput culturing formats and can result in the same microbial consortium appearing in neighboring wells, even if it was initially present in only one. Nonetheless, isolating metabolically interdependent anaerobes remains a major challenge, and the FISH-TAMB strategy was critical in guiding targeted isolation of methanogens. Importantly, although this work focused on a specific syntrophic consortium as a successful case study, the core workflow, combining FISH-TAMB for targeted in situ detection with single-cell dispensing based on fluorescence and size, is broadly applicable across diverse anoxic environments. By selecting FISH-TAMB probes tailored to the target microorganisms of interest and optimizing media and incubation conditions accordingly, this approach can be adapted to isolate and study a wide range of syntrophic interactions beyond the system described here, making it a valuable tool for future studies of complex anaerobic communities. Since *M. barkeri* was the sole microorganism capable of synthesizing tryptophan^54^, the medium composition considerably altered metabolic interactions. When proteose peptone and acetate were provided, *Aminobacterium* could degrade the small peptides and soluble protein fractions^55^, providing all essential amino acids to the other two microorganisms. In this condition, *P. bifermentans*, having fast growth, outcompeted *M. barkeri* (Figure 6 and Supplementary Data S7). With proteose peptone as the sole carbon source, *Aminobacterium* dominated by degrading peptides and producing acetate, supporting both *P. bifermentans* and *M. barkeri*, creating competition for this by-product. Conversely, when both bacto-casamino acids (lacking cysteine and tryptophan due to acid hydrolysis^56^) and acetate were provided, and cysteine was externally supplied, *M. barkeri* dominated the tri-culture system, being the sole strain capable of synthesizing tryptophan, as confirmed by LC-MS/MS analysis of extracellular metabolites. Tryptophan rapid depletion highlighted its central role in supporting the tri-culture system when acetate was present. Tryptophan exchange generated a dynamic condition where *P. bifermentans* relied on *M. barkeri* for tryptophan while competing for acetate. When bacto-casamino acids were the only carbon source, growth was severely limited, and cells lost their ability to replicate after three transfers. Although *Aminobacterium* theoretically could produce acetate from amino acids via the Stickland reaction^57,58^, no increase in acetate levels was observed, indicating an imbalance between reductive and oxidative amino acids supplementation (remaining ∼190 mg/L). If acetate was consumed by *P. bifermentans* via Wood-Ljungdahl pathway, H₂ and CO₂ would be the by-products. Nonetheless, H₂ concentrations were observed to oscillate between 0.1% and 1%, suggesting limited eventual activity of this pathway (Supplementary Data S5).

## Conclusions

This study advances our ability to study and harness microbial communities in oxygen-free environments, offering new tools for sustainable technology development. This integrative approach provides a foundation to explore how microorganisms collaborate or compete in settings relevant to bioenergy production and environmental management. These insights could accelerate the discovery of novel microorganisms for breaking down organic waste or generating renewable fuels. Ultimately, this approach bridges the gap between laboratory discoveries and real-world implementations, empowering researchers to cultivate previously unculturable microorganisms that may hold solutions for energy and environmental challenges.

## Data Availability

Sequencing data reported in this study have been submitted to the National Center for Biotechnology Information under the BioProject PRJNA1221661. All other data not reported in the main manuscript are available as Supplementary Data.

## Author contributions

G.G. contributed to the conceptualization, investigation, methodology, validation, data analysis and curation, and visualization. M.K.T.H.L. contributed to data curation. S.C. contributed to the conceptualization, supervision, and methodology. I.A. contributed to the conceptualization, supervision, methodology, funding acquisition, and project administration. **All authors revised and have given approval to the final version of the manuscript.**

## Ethics declarations

The authors declare no competing interests.

## Acknowledgements

This work was financially supported by the ERC-advanced grant 101098064 – ANAEROB. The authors thank Hector Hernan Caro Garcia and Marta Cavadini for the technical support and Antonio Grimalt-Alemany for the assistance in the computational methodology.

