## Supplementary Data S1 for "An advanced genetic-based microbial isolation strategy enables the construction of a synthetic anaerobic microbial consortium"

### An advanced genetic-based microbial isolation strategy enables the construction of a synthetic anaerobic microbial consortium


Ginevra Giangeri[a], Marie Karen Tracy Hong Lin, Stefano Campanaro[b+], Irini Angelidaki[a*+]

[a]Department of Chemical and Biochemical Engineering, Technical University of Denmark, DK-2800, Kgs. Lyngby, Denmark

[b]Department of Biology, University of Padova, Via U. Bassi 58/b, 35121, Padua, Italy

[*]Corresponding author: iria@kt.dtu.dk

[+]These authors contributed equally to this work


#### Supporting information includes:

Figures S1 to S7

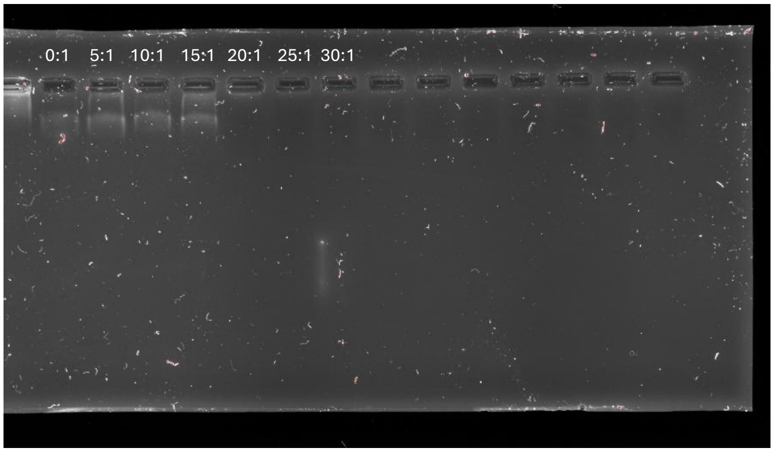


**Figure S1. Gel electrophoresis test to evaluate the complexation of the MAMS-MB and the CPP R9 in fixed molar ratios.** From left to right, the first well is the gene ruler, the second is the MB without any CPP, and the following are the increasing molar ratios CPP:MB. The lack of a physical band in the gel represents the complete complexation of all MB to the CPP.

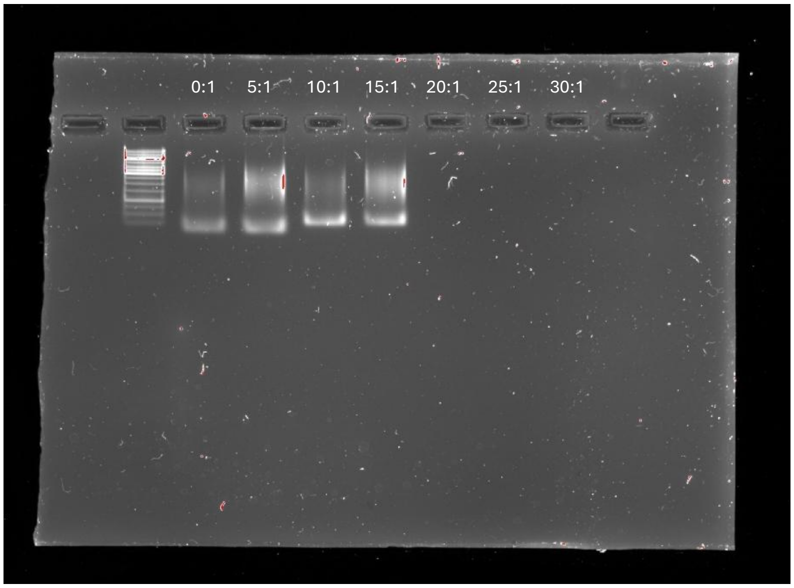


**Figure S2. Replicate 2 of the same gel electrophoresis test as in Figure S1.** The increasing molar ratio seems to obstruct the migration of the MB.

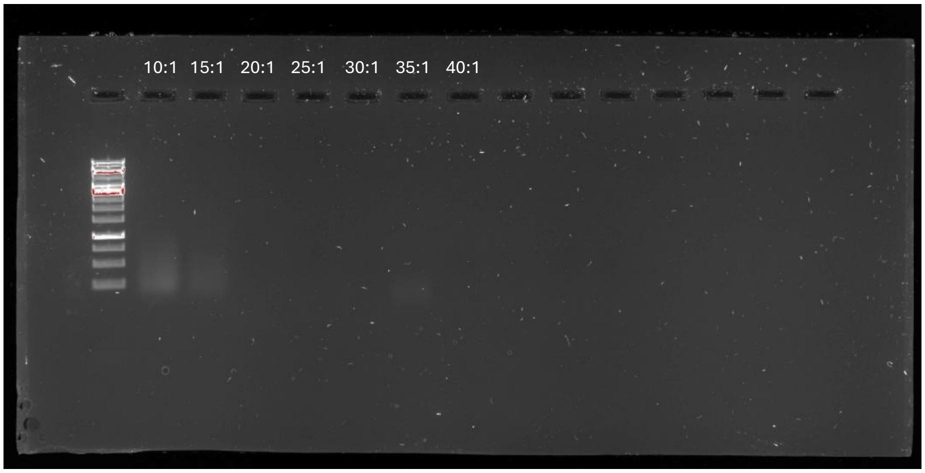


**Figure S3. Replicate 3 of the same gel electrophoresis test as in Figure S1 but at higher molar ratios.** The test confirms that the molar ratio 20:1 satisfies the full complexation of CPP and MB, while higher ratios (e.g. 35:1) seem to affect or provide unstable complexation.

| | 1 | 2 | 3 | 4 | 5 | 6 | 7 | 8 | 9 | 10 | 11 | 12 | |
|---|---|---|---|---|---|---|---|---|---|---|---|---|---|
| A | SPL1 | SPL1 | SPL2 | SPL2 | SPL3 | SPL3 | SPL1 | SPL1 | SPL2 | SPL2 | SPL3 | SPL3 | Well ID |
| B | CTL1 | CTL1 | CTL1 | CTL1 | CTL1 | CTL1 | CTL2 | CTL2 | CTL2 | CTL2 | CTL2 | CTL2 | Well ID |
| C | BLK | BLK | BLK | BLK | BLK | BLK | BLK | BLK | BLK | BLK | BLK | BLK | Well ID |
| D | CTL3 | CTL3 | CTL3 | CTL3 | CTL3 | CTL3 | CTL4 | CTL4 | CTL4 | CTL4 | CTL4 | CTL4 | Well ID |
| E | SPL7 | SPL7 | SPL8 | SPL8 | SPL9 | SPL9 | | | | | | | Well ID |
| F | | | | | | | | | | | | | Well ID |
| G | | | | | | | | | | | | | Well ID |
| H | | | | | | | | | | | | | Well ID |

**Results**

| | |
|---|---|
| Actual Temp. | 37.1 |
| Actual Temp. | 37.1 |
| Actual Temp. | 37.0 |

| | 1 | 2 | 3 | 4 | 5 | 6 | 7 | 8 | 9 | 10 | 11 | 12 | |
|---|---|---|---|---|---|---|---|---|---|---|---|---|---|
| A | 25644 | 13318 | 26063 | 16764 | 6853 | 7033 | 22977 | 19222 | 32191 | 24805 | 3997 | 3829 | Read 1:490,520 |
| | 26060 | 13361 | 26413 | 16919 | 6893 | 7089 | 23902 | 19915 | 33289 | 25698 | 4065 | 3906 | Read 2:490,520 |
| | 26191 | 13578 | 26276 | 17103 | 6897 | 7146 | 23904 | 19842 | 33649 | 25789 | 4172 | 4089 | Read 3:490,520 |
| B | 3991 | 4022 | 2556 | 2530 | 3480 | 3520 | 9627 | 9582 | 6561 | 6258 | 7621 | 6753 | Read 1:490,520 |
| | 3965 | 3994 | 2630 | 2565 | 3607 | 3516 | 9925 | 9631 | 6511 | 6187 | 7762 | 6825 | Read 2:490,520 |
| | 4015 | 4014 | 2646 | 2597 | 3594 | 3475 | 10089 | 9919 | 6690 | 6391 | 7902 | 6898 | Read 3:490,520 |
| C | 650 | 636 | 667 | 681 | 686 | 698 | 674 | 654 | 680 | 658 | 646 | 657 | Read 1:490,520 |
| | 627 | 605 | 666 | 666 | 691 | 693 | 641 | 701 | 697 | 670 | 639 | 654 | Read 2:490,520 |
| | 593 | 647 | 644 | 693 | 675 | 698 | 657 | 644 | 674 | 667 | 637 | 685 | Read 3:490,520 |
| D | 4715 | 4667 | 3305 | 2969 | 2716 | 2516 | 1248 | 841 | 1173 | 852 | 1576 | 1198 | Read 1:490,520 |
| | 4704 | 4633 | 3300 | 3052 | 2688 | 2592 | 1255 | 863 | 1190 | 837 | 1558 | 1242 | Read 2:490,520 |
| | 4694 | 4602 | 3357 | 3017 | 2731 | 2535 | 1195 | 835 | 1204 | 912 | 1582 | 1222 | Read 3:490,520 |
| E | 17533 | 16394 | 17984 | 19743 | 12758 | 15395 | | | | | | | Read 1:490,520 |
| | 17276 | 16623 | 17547 | 18861 | 12782 | 15227 | | | | | | | Read 2:490,520 |
| | 17831 | 16885 | 17418 | 19597 | 13085 | 15802 | | | | | | | Read 3:490,520 |
| F | | | | | | | | | | | | | Read 1:490,520 |
| | | | | | | | | | | | | | Read 2:490,520 |
| | | | | | | | | | | | | | Read 3:490,520 |
| G | | | | | | | | | | | | | Read 1:490,520 |
| | | | | | | | | | | | | | Read 2:490,520 |
| | | | | | | | | | | | | | Read 3:490,520 |
| H | | | | | | | | | | | | | Read 1:490,520 |
| | | | | | | | | | | | | | Read 2:490,520 |
| | | | | | | | | | | | | | Read 3:490,520 |

**Figure S4. Hybridization test using FISH-TAMB “MAMS”, Methanosarcina barkeri DSM800 as positive control, Actinobacillus succinogenes 130Z as negative control, and the mixed culture fed with acetate as test.** In the layout, the acronyms are the following: SP1 *M. barkeri* DSM800 at 30% $CH_4$ production + FISH-TAMB, SP2 *M. barkeri* DSM800 at 70% $CH_4$ production + FISH-TAMB, SP3 *Actinobacillus succinogenes* 130Z + FISH-TAMB, CTRL1 MB:CPP ratio 10:1, CTRL2 MB:CPP 0:1, BLANK Dulbecco’s Phosphate Buffered Saline, CTRL3 MB:CPP 30:1, CTRL4 MB:CPP 20:1, SP7 mixed culture at 30% $CH_4$ production + FISH-TAMB, SP8 mixed culture at 70% $CH_4$ production + FISH-TAMB, SP9 mixed culture at $CH_4$ production > 80% + FISH-TAMB.

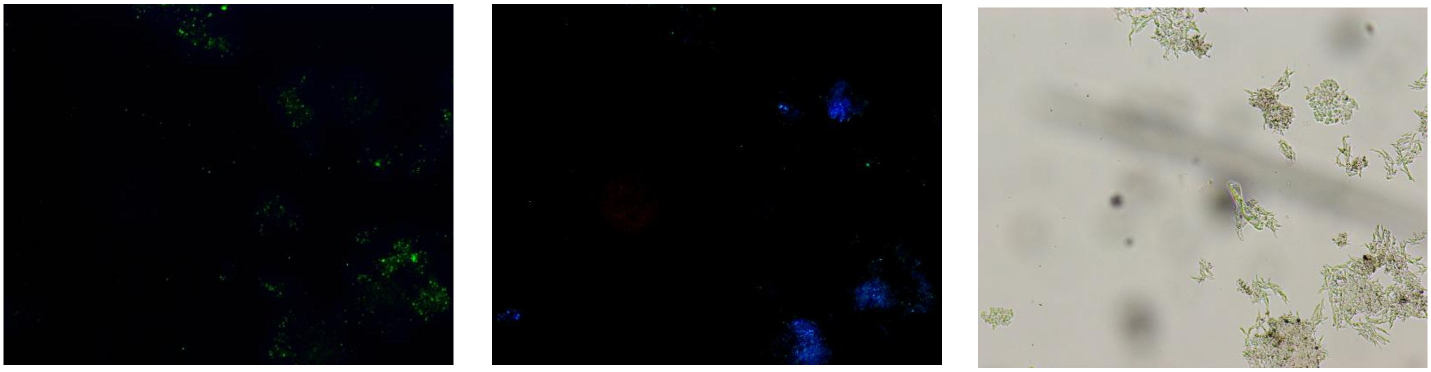

**Figure S5. FISH-TAMB probe from Harris and colleagues evaluated using fluorescence microscopy.** (left) validation of FISH-TAMB probe at ex/em 490/520 nm. The autofluorescence of coenzyme F420 (center) was observed as an indicator of methanogen viability. A brightfield image (right) of the mixed community was also captured to highlight the presence of other non-labeled bacteria.

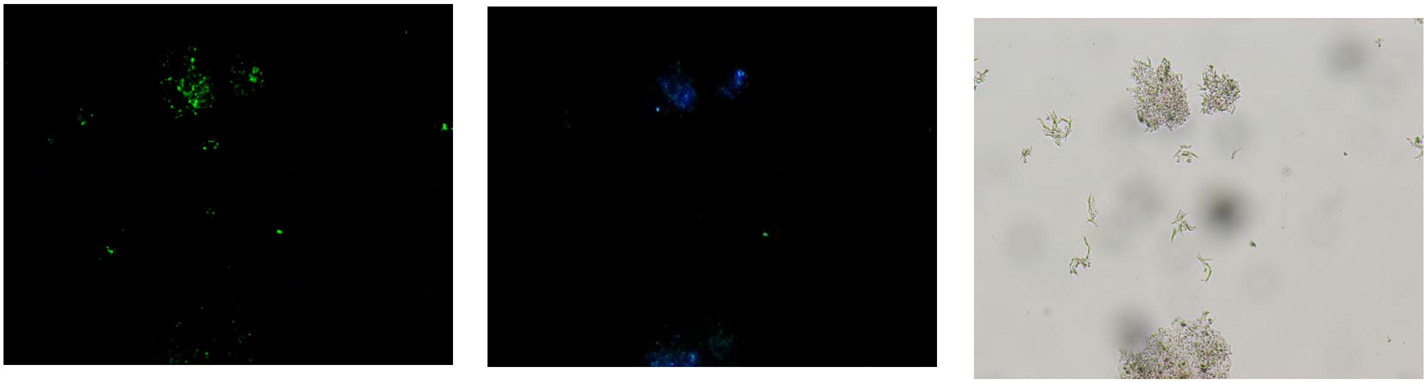

**Figure S6. FISH-TAMB probe “H” evaluated using fluorescence microscopy.** (left) validation of FISH-TAMB probe at ex/em 490/520 nm. The autofluorescence of coenzyme F420 (center) was observed as an indicator of methanogen viability. A brightfield image (right) of the mixed community was also captured to highlight the presence of other non-labeled bacteria.

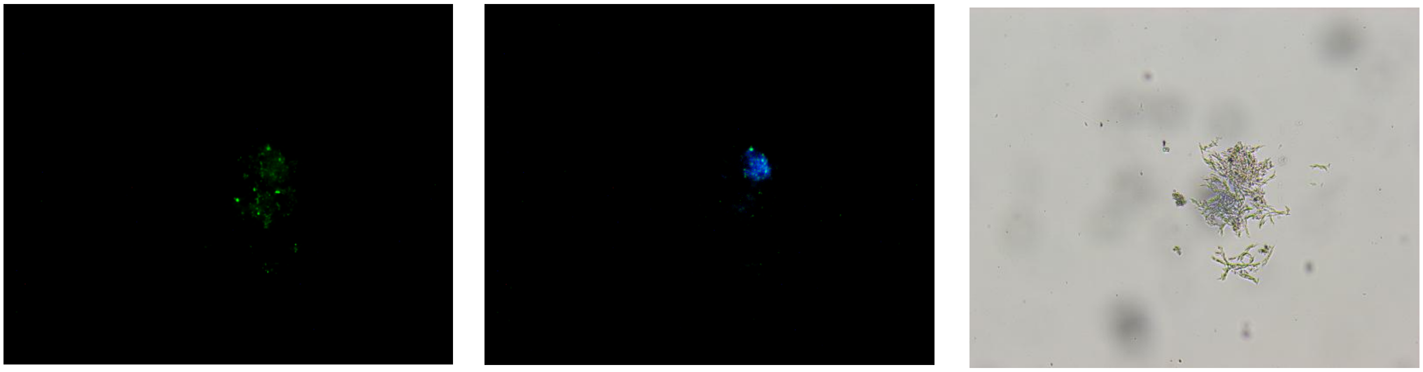

**Figure S7. FISH-TAMB probe “MAMS” evaluated using fluorescence microscopy.** (left) validation of FISH-TAMB probe at ex/em 490/520 nm. The autofluorescence of coenzyme F420 (center) was observed as an indicator of methanogen viability. A brightfield image (right) of the mixed community was also captured to highlight the presence of other non-labeled bacteria.
